# Integrated CryoEM and Solid-State NMR Structure of a Disease-Relevant Alpha-Synuclein Fibril

**DOI:** 10.64898/2026.12.23.772711

**Authors:** Owen A. Warmuth, Michael J. Rau, Katherine Basore, Alexander M. Barclay, Collin G. Borcik, Dhruva D. Dhavale, Jennifer Y. O’Shea, Ruixian Han, Moses H. Milchberg, Joshua A. Pierson, Juan C. Sanchez, Charles D. Schwieters, Brock Summers, Chad M. Rienstra, Elizabeth R. Wright, Paul T. Kotzbauer

**Affiliations:** Department of Biochemistry, University of Wisconsin-Madison, Madison, WI, 53706, USA; Department of Pathology and Immunology, Washington University School of Medicine, St. Louis, Missouri, USA; Department of Neurology and Hope Center for Neurological Disorders, Washington University School of Medicine, St. Louis, MO, 63110, USA; Computational Biomolecular Magnetic Resonance Core, National Institute of Diabetes and Digestive and Kidney Diseases, National Institutes of Health, Bethesda, MD, 20892, USA; Department of Biophysics and Computational Biology, University of Illinois Urbana-Champaign, Urbana, IL, 61801, USA

**Author notes:** These authors contributed equally to this work (Owen A. Warmuth, Michael J. Rau).

**Keywords:** α-synuclein, cryo-electron microscopy, solid-state NMR, multiple system atrophy, positron emission tomography

## Abstract

Parkinson Disease, Lewy Body Dementia, and Multiple System Atrophy are neurodegenerative diseases characterized by the formation of inclusion bodies in the brain containing fibrillar assemblies of the protein alpha-synuclein (Asyn). Diagnosing and differentiating between disease types has proved challenging in the absence of sensitive assays, though the relatively recent development of positron emission tomography (PET) tracers holds promise for early diagnosis, disease progression monitoring, and treatment. Development of imaging ligands has been aided in large part by existing structures of Asyn fibrils, with a series of binding sites identified using the first full length structure (PDB: 2N0A). Many *in vitro* studies probing binding and ligand development have used a common protocol for fibril production, though work by Barclay *et al.* (2018) suggested that these fibril preparations may not be entirely identical to structures used for *in silico* screenings. We report the high-resolution structure of fibrils prepared under these *in vitro* conditions using an integrated approach combining cryogenic electron microscopy (CryoEM) and solid-state nuclear magnetic resonance (SSNMR) data. The resulting fibril structure reveals a pathologically relevant structural motif to which we report site-specific binding of a compound identified as a lead for PET imaging ligand development and corroborate these findings with autoradiography performed on post-mortem Multiple System Atrophy brain tissue.

## Introduction

Alpha-synuclein (Asyn) is an intrinsically disordered protein involved in synaptic vesicle regulation and maintenance (1); however, Asyn can misfold, forming long, β-sheet rich, filamentous aggregates both *in vitro* (*2, 3*) and *in vivo* (*4–6*) in patients with various neurodegenerative disorders including Parkinson disease (7–9), Lewy body dementia (9, 10), and Multiple System Atrophy (MSA) (11–13), collectively referred to as synucleinopathies. These fibrils deposit into neuronal cytoplasmic, neuritic, and glial cell inclusions known as Lewy bodies, Lewy neurites, and glial cytoplasmic inclusions. The presence of such inclusions, in which fibrils represent the chief component, is the pathological hallmark of these diseases, and the Asyn fibrils found within have been shown to exhibit atomic-level structural differences with Asyn fibrils prepared *in vitro* (14).

Atomic-level structural determination of Asyn fibrils has rapidly accelerated as techniques such as solid-state nuclear magnetic resonance (SSNMR) spectroscopy and cryogenic electron microscopy (CryoEM) provide increasingly high-resolution data, allowing insights into morphological similarities and differences across pathologies (4–6, 15, 16). Advances in automated particle picking and helical reconstruction techniques within software packages such as Relion (17) and cryoSPARC (18) have enabled high-resolution EM density refinement leading to expedited determination of amyloid structures by CryoEM. In tandem, advances in magnetic field strength, ^13^C-detection sensitivity (19), and automated assignment (20) have enabled SSNMR to remain both an independent and complimentary technique for structure determination of highly symmetric macromolecular complexes like amyloid fibrils. That withstanding, amyloid fibrils represent a unique challenge for structure determination workflows in both CryoEM and SSNMR. Classical particle picking in EM utilizes circular points encapsulating individual molecules with 3D refinement performed on a spherical density. The fibrillar nature of amyloid structures necessitated new particle picking methods which took advantage of the inherent twist of many fibril polymorphs to delineate asymmetric units. As for SSNMR, the translational symmetry of fibrils means that spectra used to determine inter-atomic distances will resolve both *intra*-molecular and *inter*-molecular contacts between individual monomers and protofilaments. Each technique provides unique advantages for structure determination, and combining both to provide accurate structures has already been successfully demonstrated (21–23).

The push for high-resolution determination of Asyn structures is motivated in part by the development of small molecule imaging ligand radiotracers (SILs) which aid in characterization of both onset and progression of the disease (24–26). Diagnosis of neurodegenerative disorders like Parkinson’s Disease historically relied on somatic symptoms presenting later in disease progression, precluding the possibility of early clinical diagnosis and initiation of treatment. Development of SILs for detection of amyloid beta and tau-based neurofibrillary tangles has proven to be an effective strategy in detection of early signs of disease onset of Alzheimer disease (27, 28). A major obstacle in the development of PET imaging agents for synucleinopathies is identification of ligands which selectively bind to Asyn aggregates over the much more abundant tau fibrils as well as amyloid beta filaments present in a subset the brains of synucleinopathy patients (9, 29, 30).

Previous studies have identified binding sites on Asyn fibrils for several high-affinity SILs using computational models (31, 32). These *in silico* screenings utilized the SSNMR-derived *in vitro* Asyn structure determined from fibrils formed in 50 mM phosphate buffer (PDB: 2N0A) (16). On the other hand, many SIL characterization studies used Tris-HCl buffer conditions to carry out fibril formation and binding assays and to demonstrate ligand specificity (33–37). An SSNMR chemical shift perturbation (CSP) analysis performed on the Tris-Asyn samples suggests that both *in vitro* prepared Phosphate-Asyn fibrils (IV_Phos_) and *in vitro* prepared Tris-Asyn fibrils (IV_Tris_) fibrils formed at identical ionic strength exhibit a high degree of structural similarity throughout residues G68-K96 which form the orthogonal beta-serpentine Greek-key motif reported first by Tuttle *et al.* 2016 (16). This region encompasses one predicted high-affinity SIL binding site (site 9) in which hydrophobic and cation-pi interactions between SILs and solvent-exposed residues G86-F94-K96 provide a tight binding motif for a series of potential candidates (31). The same CSP study, however, indicated possible structural differences for residues surrounding H50 and further into the N-terminus. This region contains several other proposed binding sites including site 3 (K45-V48-H50), site 13 (K43-K45-V48-H50) and site 2 (Y39-S42-T44) indicating that IV_Tris_ may exhibit tertiary structural differences in an area critical for screening and development of high-affinity radioligands (38).

Elucidation of the structural differences between IV_Phos_ and IV_Tris_ fibrils requires the determination of a high-resolution atomic model; however, assignment degeneracy and cross peak overlap in SSNMR as well as structural heterogeneity observed in CryoEM density maps prevented independent determination of an accurate, atomic-resolution model via a single method. Here, we delineate an integrative, iterative approach to fibril structure determination using data from both SSNMR and CryoEM with initial modeling in Phenix (39) and Coot (40) followed by final refinement using Xplor-NIH (41) and the automated assignment algorithm, PASD (20, 42, 43). We then probe the specific interactions of ligands proposed to bind to site 9, within the Greek key, and show that these same ligands show specificity for Asyn fibrils in glial cytoplasmic inclusions (GCIs) in post-mortem tissue from MSA patients. These findings outline a general methodology for incorporating EM and NMR data for challenging systems and provide structural and biophysical evidence that Asyn fibrils in cases of MSA adopt a similar fold to fibrils produced *in vitro.* The implications therein are that large quantities of clinically relevant Asyn fibrils can be produced *in vitro* and that assays performed on these fibrils have direct consequences for the advancement of diagnostic tools in the characterization and treatment of synucleinopathies.

## Results

### CryoEM Data Reveals a Two Protofilament Fibril

Alpha-synuclein fibrils formed in Tris-HCl buffer according to Bagchi *et al.* (2013) were dialyzed into 20 mM HEPES buffer, frozen on glow-discharged copper grids and imaged with a Titan Krios electron microscope at 300 kV. 5472 movies were collected and motion corrected using MotionCor2 through Relion. Figure 1A shows a micrograph of the fibrils exhibiting sufficient twist for helical reconstruction. From these movies, 4240 filaments were manually picked from 1246 micrographs. 2D classification was carried out using 77,129 particles with an extracted box size of 250 pixels. Representative classes are shown in Figure 1B. 3D helical reconstruction was performed on a selected set of 71,702 particles using a 40A LP cylinder as an initial model with C2 symmetry imposed. Figure 1C shows a cross section of the 3D class used for refinement and polishing, representing 37,335 particles. A complete graphical outline of the workflow can be found in Figure S1. The full electron density map following 3D refinement is shown in Figure 1D with insets providing a closeup of the inter-filament space and a slice along the fibril axis. From the 3D reconstruction, we observe these fibrils exhibit a disordered interface with a separation between protofilaments of approximately 37 Å. The fibrils exhibit a 4.8 Å rise consistent with other structural studies of Asyn fibrils, but with individual monomers related by C2 symmetry. Figure 1D also includes a mask of the 3D map colored by local resolution, with the highest (∼3 Å) resolution colored in blue within the fibril core and solvent-exposed regions of lower (∼4 Å) resolution in green.

**Figure 1.**
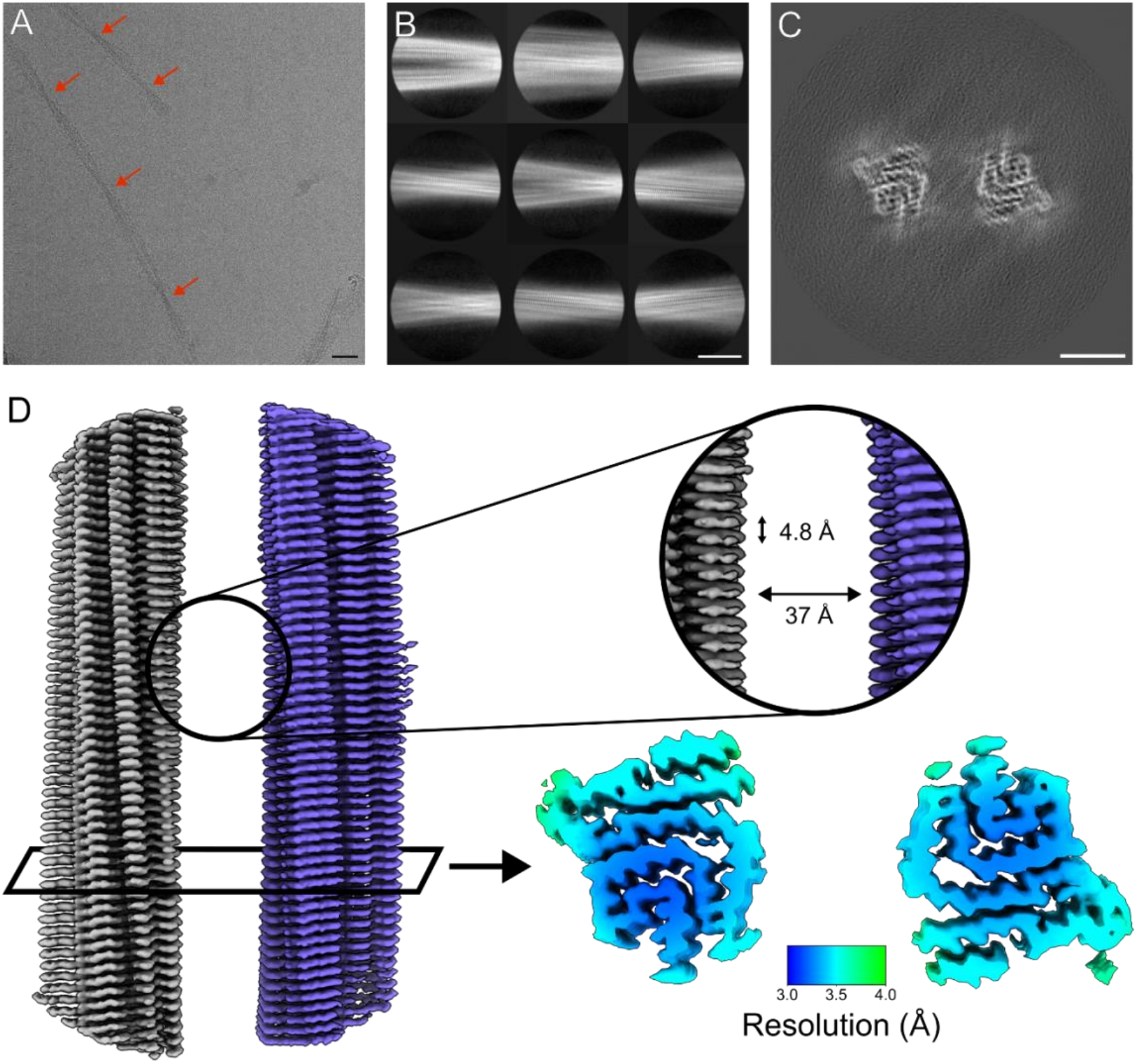
A) Representative micrograph of alpha-synuclein fibrils. Red arrows indicate crossings due to twist. Scale bar is 300 Å. B) Selected 2D class averages. Scale bar is 100 Å. C) Cross section of alpha-synuclein fibrils perpendicular to the helical axis. Scale bar is 50 Å. D) Final 3D density map at 3.1 Å resolution. Distance between protofilament centroids is ∼90 Å, interfacial distance is ∼40 Å. Rise between rungs is 4.8 Å.

### SSNMR Assignments Allow Accurate Modeling

Uniformly labeled, ^13^C, ^15^N Asyn fibrils were prepared by adding labeled monomer to fibril seeds prepared according to Bagchi *et al.* (2013) in Tris-HCl buffer. Fibrils were separated from the supernatant by centrifugation, dried under nitrogen gas, rehydrated to 40% w/w, and packed into a 3.2 mm thin wall rotor. We then conducted a series of 2D ^13^C-^13^C and ^15^N-^13^C, 3D ^15^N-^13^C-^13^C, ^13^C-^15^N-^13^C, and ^13^C-^13^C-^13^C and 4D ^13^C-^15^N -^13^C-^13^C experiments (Table S1) to expand on the backbone and sidechain assignments reported previously by Barclay *et al.* (2016). Figure 2A shows a ^13^C-^13^C correlation spectrum with assignments labeled. Contours are drawn at 6 x RMS noise. Data were processed with cubic sine apodization. Previously, Barclay *et al.* reported two sets of resonances for residues T44 – V48. We observe this phenomenon in our data as well, though we were able to determine that only a single state contains interconnectivity between T44 and residues which occur earlier in the primary sequence comprising the extended, ordered N-terminus. The unambiguous determination of these additional backbone assignments required the use of several spectra simultaneously to avoid mis-assignment of one of the three KTKEGV repeats within this region of the sequence, which can appear as overlapped signals in a single spectrum. Our assignment strategy primarily consisted of using a 3D Cα-N-(co)-Cα and 4D Cα-N-CO-Cα spectrum along with a 3D CX-CX-CX broadband correlation spectrum with 50 ms DARR (44) mixing between each carbon dimension. In concert, these spectra allowed us to establish sequential connectivity and to uniquely determine sidechain resonance assignments. The assignment procedure is outlined in Figure 2B and 2C showing examples of both the 3D CX-CX-CX and the 3D CA-N-(co)-CA experiments which allowed disambiguation and extension of assignments which were not previously possible due to sensitivity and dimensionality restrictions. Assignment completeness for all backbone and sidechain ^13^C and ^15^N chemical shifts is ∼95% for residues which exhibited continuous backbone connectivity (Q24 – K97, Figure S2A). Backbone assignments allowed estimation of order parameter, backbone dihedral angles (using TALOSN (45)), and β-strand propensity as outlined in Figure S2. A complete list of atomistic assignments used can be found in Table S2. In addition to experiments collected with the primary goal of resonance assignment generation, 2D and 3D carbon-correlation spectra with long DARR mixing times were collected to identify long-range contacts within the structure (Table S1).

**Figure 2.**
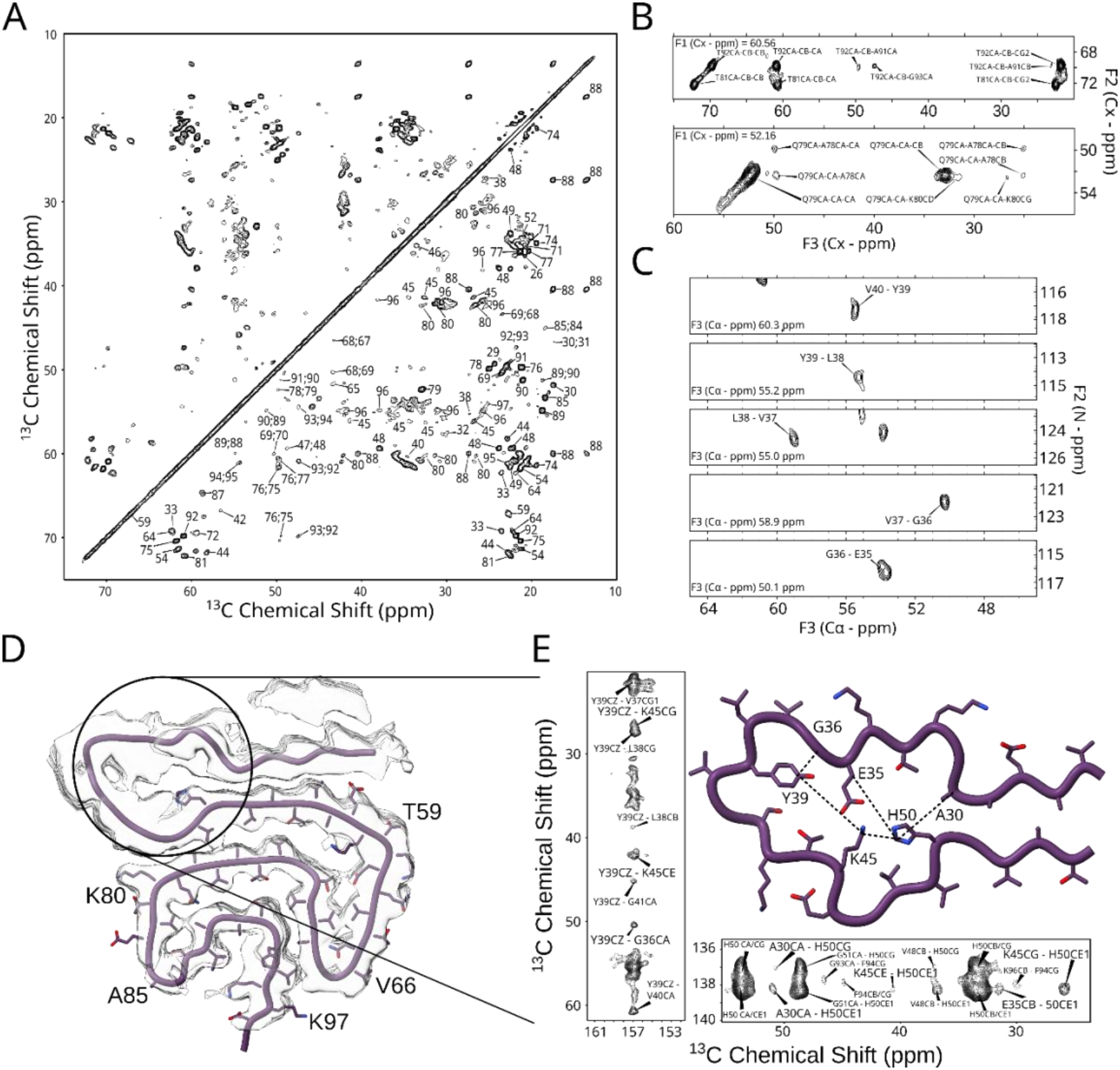
A) CC correlation spectrum with 50 ms DARR mixing showing primarily intra-residue contacts labeled with residue number only. B) Broadband carbon-correlation 3D experiment showing strip plots showing correlations from T92, T82, and Q79 to their respective sidechains and neighboring residues. C) Strip plots from a CA-N-(co)-CA 3D experiment for assignments from V40 to E35. This residue stretch could not be confidently assigned in data acquired with lower dimensionality, field strength, or sensitivity. D) The extent to which the structure could be accurately determined using the CryoEM density alone. Below residue 49, the local resolution was too low to accurately model sidechain conformations. E) Key contacts identified in the SSNMR data that allowed accurate modelling of the lowest resolution portion of the structure. All contours are drawn at 6 x RMS noise.

Phenix (39) was used to thread the primary sequence of residues 48-97 into the electron density map (Figure 2D). Modeling of the N-terminal fragment preceding residue 48 was attempted, but low resolution of the density map within this region precluded precise modeling. Analysis of a 2D carbon-correlation SSNMR spectrum with 500 ms DARR mixing revealed several key long-range contacts within this region that helped define the structure of the loop surrounding residue Y39. Shown in Figure 2E, contacts from K45 and G36 to the ζ carbon of Y39 as well as contacts from H50 to A30, K45, and E35 were used to model the loop in Coot (40), followed by successive refinement in Phenix using a series of SSNMR-derived restraints as input (Table S3). The electron density taken together with SSNMR data allowed us to develop an approximate backbone conformation for residues 21-97 with sidechains fit through molecular dynamics with flexible fitting.

### Joint Refinement of Initial Model Improves Convergence

To determine the precise orientation of sidechains and establish the accurate tertiary structure of the fibrils, we employed the program Xplor-NIH (46, 47) to first generate a series of possible models docked into the density map starting from the initial coordinates (Figure 3A). For simplicity, Phenix (39) was used to extract a single protofilament and structure calculations were performed using only this filament. To preserve the translational symmetry of the fibril and account for potential *inter*- and *intra*-molecular contacts in the data, each Xplor-NIH calculation was performed with an explicitly modeled 5-mer while using the posDiffPot to preserve tertiary structure across all monomers. Once an ensemble of docked atomic coordinates was generated, the resonance list and peak lists from a series of SSNMR carbon-correlation spectra were used to generate *inter*-atomic distance restraints using the probabilistic assignment algorithm for automated structure determination (PASD (20)) implemented in Xplor-NIH. Specifically, two 2D CX-CX spectra, one with 125 ms and another with 500 ms DARR mixing, a 3D CX-CX-CX spectrum with 50 ms between the two indirect dimensions and 500 ms DARR mixing between the first indirect and the direct dimension, and two N-C(α/O)-CX experiments with 125 ms DARR mixing were used (Table S1). Notably, PASD considers each assignment as constituting either an *intra*- or *inter*-molecular contact, and so no explicit definition is necessary. Peaks were picked using the iPick (48) peak detection module distributed within NMRFAM-Sparky (49) for all spectra. Initial matching of peaks to resonance assignments and network analysis were performed according to published procedures (42, 43). Following two successive simulated annealing passes, restraints with likelihoods above 90% were extracted and used for the final structure calculation and refinement. These restraints are shown in Figure 3B. The number of peak assignments and long-range distances per spectrum as well as overall mean peak degeneracy throughout this process are outlined in Figure S3. Two rounds of simulated annealing were then performed starting with the lowest energy structure from initial modeling and included energetic contributions from both the CryoEM density map as well as the SSNMR-derived distance restraints (Table 1). The result of the final refinement step is a bundle of the 10 lowest energy structures which exhibit a heavy-atom RMSD of 0.2 Å for residues T22-K96. Therefore, the incorporation of data from both CryoEM and SSNMR effectively improved the structural resolution from a 3.1 Å map to a 0.2 Å SSNMR bundle.

**Figure 3.**
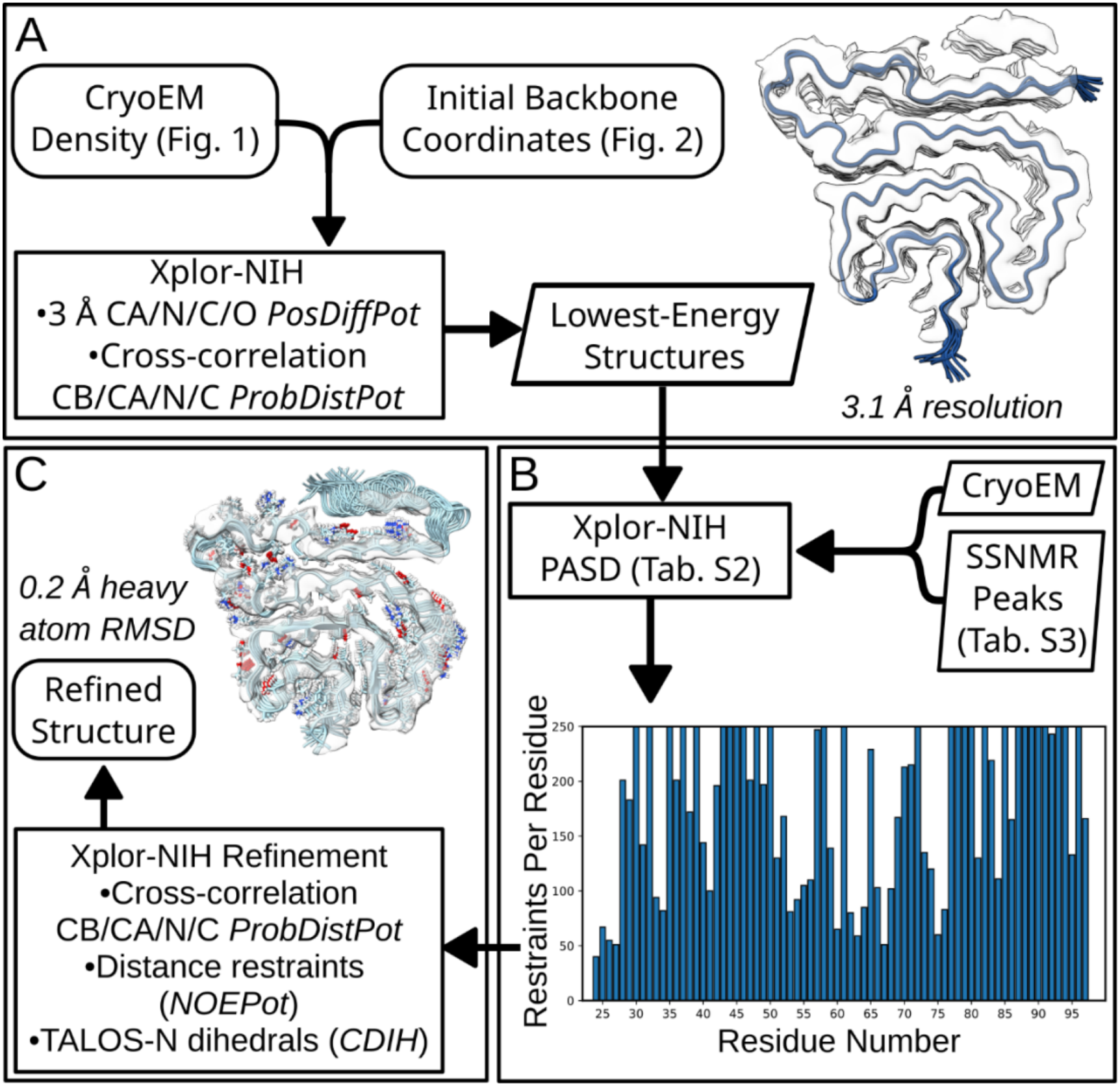
A) Workflow for docking initial model into EM density and resultant top 10 lowest energy structures. B) Workflow for automatically determining NMR distance restraints using PASD with lowest energy structures from (A) used as starting coordinates. The resultant restraints per residue are shown with the Y-axis capped at 250 restraints to show detail. C) EM density and distance restraints were incorporated into a final refinement step. The top 10 lowest energy structures are shown.

**Table 1.** Summary of SSNMR Derived Distance and Dihedral Restraints.

|  |  |
|---|---|
| Total distance restraints | 4,231 |
| Intra-residue \|i−j\|=0 | 526 |
| Sequential \|i−j\|=1 | 358 |
| Medium-range \|i−j\|=2–4 | 1,938 |
| Long-range \|i−j\|≥5 | 1,409 |
| Upper bounds ≤6 Å | 1,341 (31%) |
| Upper bounds 6–8 Å | 1,861 (44%) |
| Upper bounds 8–10 Å | 1,029 (24%) |
| Total dihedral restraints | 141 |
| φ restraints | 57 |
| ψ restraints | 57 |
| χ<sub>1</sub> restraints | 27 |
| Total restraints (distance + dihedral) | 4,372 |

### Joint Refined Model is Structurally Similar to Ex Vivo MSA Fibrils

Following joint refinement, we reintroduced the second protofilament onto its symmetry-related map. Figure 4A shows the lowest energy structure from the calculation highlighting the inter-filament distance of 34 Å measured from the Nζ atom of K60 for each protofilament. This region must also contain some stabilizing, disordered interface, though we were not able to resolve any NMR signals nor CryoEM density in this region. A cartoon representation showing the localization of charged, polar, and non-polar amino acids is shown in Figure 4B. The additional β-strand in the N-terminal region appears to be stabilized by the presence of a steric zipper forming between residues G25 – A29 and G51 – V55. The fibril structure presented in this study retains the overall tertiary fold of *ex vivo* fibrils prepared from post-mortem MSA tissue. Figure 5C shows an overlay of one protofilament of MSA fibrils (PDB: 6XYQ chain F) with the lowest energy structure following joint refinement from this study. The all-atom RMSD between residues 46-97 is 1.4 Å indicating a high degree of structural similarity for the hydrophobic core between the fibrils in this study and those extracted from MSA patient brain tissue. This further supports the utility of certain *in vitro* preparations in design and screening of SILs.

**Figure 4.**
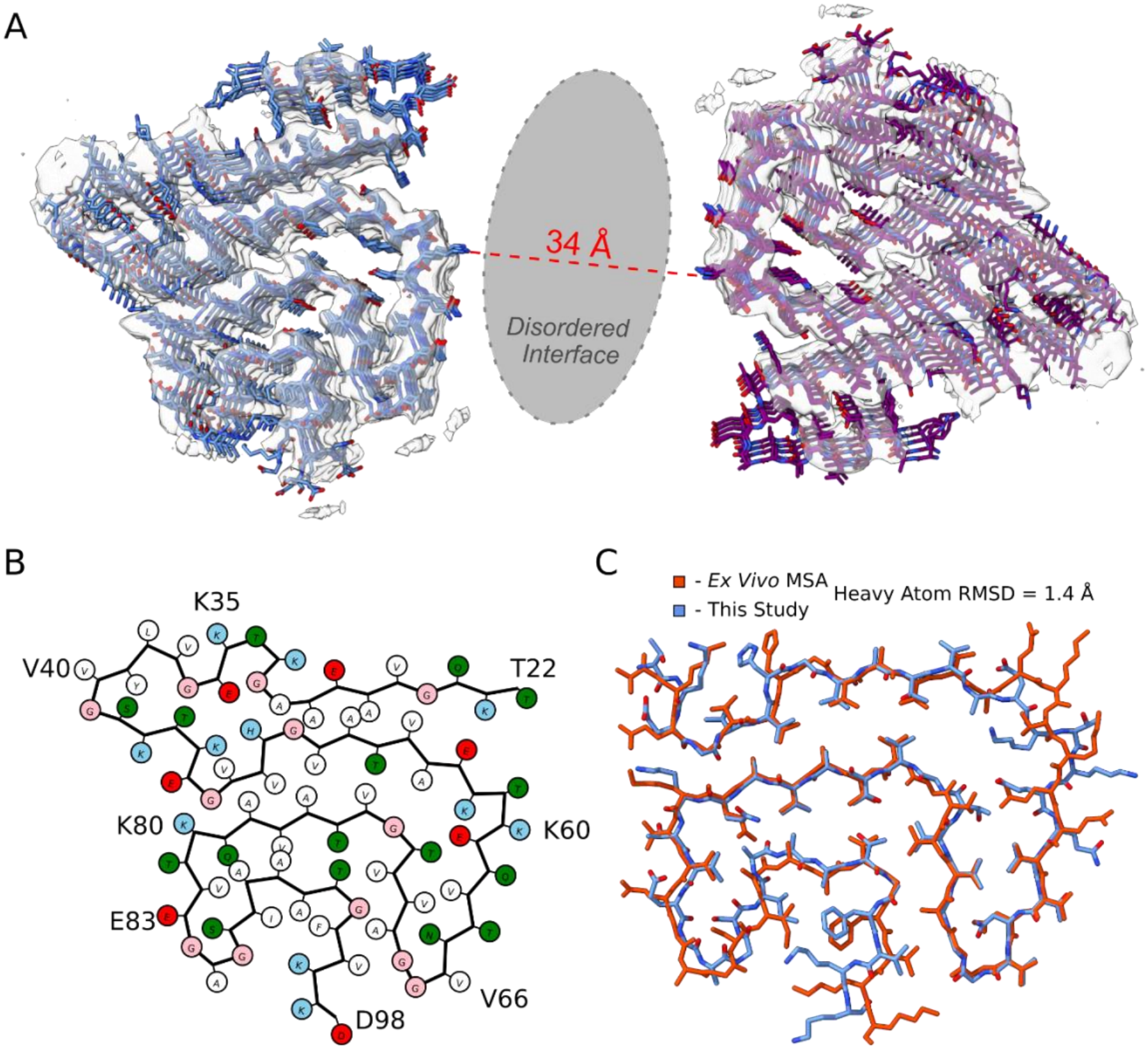
A) Lowest-energy structure from Xplor-NIH refinement superimposed on the cryoEM density highlighting the disordered interface between the two protofilaments. B) Cartoon diagram of structured residues within the ordered core. C) Lowest-energy structure superimposed on one protofilament of the ex-vivo MSA fold (PDB: 6XYQ chain F). All atom RMSD between residues 46 to 97 is 1.4 Å

**Figure 5.**
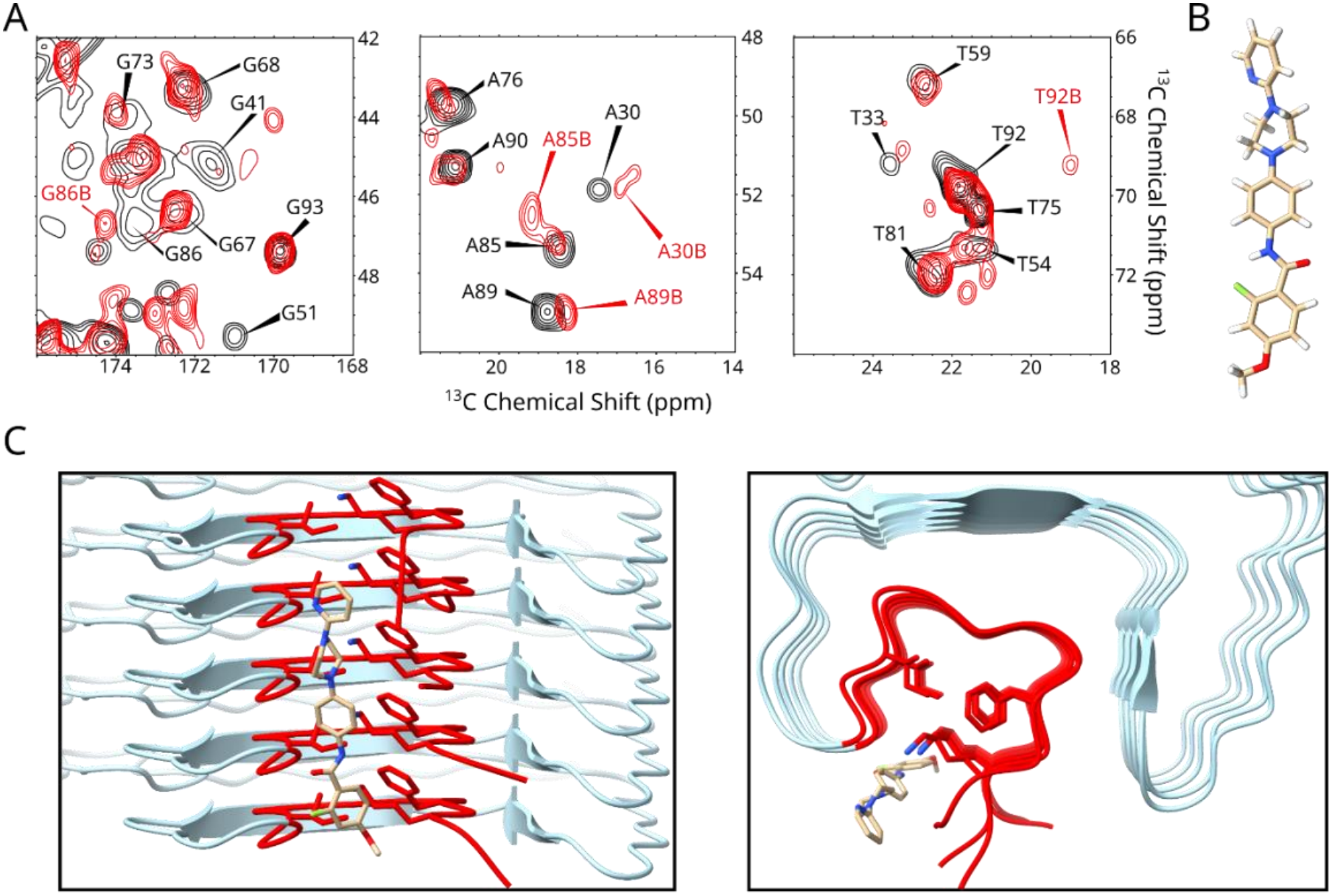
A) SSNMR chemical shift perturbations within the glycine CA-CO, alanine CA-CB, and threonine CB-CG2 regions for a carbon-correlation 2D spectrum. The apo (black) and BF1561-bound (red) spectra are overlaid with red arrows highlighting shifted peaks. Contours are drawn at 6 x RMS noise. B) The geometry-optimized structure of BF1561 generated from Gaussian. C) The region comprising site 9 (red) within the Greek Key and the lowest energy binding pose of BF1561 as determined by AutoDock.

### SSNMR Chemical Shift Perturbations Validate Ligand Binding Sites

While the additional N-terminal structured region may affect the interaction of small molecules with binding sites surrounding H50 and Y39, the similarity of the Greek key motif with other Asyn fibril conformers is likely to produce similar interactions at site 9 (G86-F94-K96). To study interactions of potential small molecule ligands with this site, we prepared fibrils under identical conditions to those in this structural study and incubated them with a 5:1 molar excess of a radioligand reported to bind to site 9 – BF1561. A carbon-correlation spectrum was acquired on the sample and chemical shifts were mapped from the apo resonance assignments onto these spectra. Several regions stood out with obvious perturbations for A85, G86, A89, T92, as well as A30, T33, and G51 (Figure 5A). To quantify the effects of ligand binding, we performed a chemical shift perturbation (CSP) analysis of peaks that could be mapped from the apo spectra onto the BF1561-bound spectra (Figure S4). This analysis shows significant CSPs (> 1 standard deviation above 20% trimmed mean) for residues G25, A30, E46, G47, G51, A53, T64, T72, G84, A85, I88, A91, and K97. Residues I88, F94, and K96 within site 9 were allowed complete sidechain flexibility in docking calculations carried out using AutoDock4 with GPU acceleration (50) with a Gaussian (51) geometry-optimized radioligand candidate BF1561 (Figure 5B). These residues are highlighted in red in Figure 5C with the lowest-energy binding pose overlaid onto the structure. Both top and side views are shown emphasizing the inculcation of the ligand into site 9.

### BF1561 and BF2646 Binding to MSA Tissue

Given their high degree of structural similarity with ex vivo MSA fibrils, we hypothesized that IV_Tris_ fibrils can be utilized pre-clinically to develop PET ligands with specificity for Asyn fibrils accumulating in MSA brains. To identify PET tracers pre-clinically, working with postmortem brain homogenates has been challenging given the limited quantities of *ex vivo* Asyn fibrils, the lower specific to non-specific binding ratio, and potential for false positive results due to off target binding. Therefore, to screen and identify newer PET ligands with MSA specificity, IV_Tris_ fibrils have the advantage of being an alternative substitute for MSA *ex vivo* fibrils. Compounds BF1561 and BF2646, structural analogs of each other, were previously identified as early leads in the development of PET ligands for Asyn accumulation in PD (Figure 6A). Using [^3^H]BF1561 and [^3^H]BF2646, we observed that these ligands bind IV_Tris_ fibrils with relatively high affinity, exhibiting K_d_ values of 17 nM and 8.4 nM, respectively, in homologous competition radioligand binding assays (Figure 6B-C). In molecular docking studies, these ligands are predicted to bind at site 9 (containing G86-F94-K96) on IV_Phos_ fibrils (31) (PBD 2N0A). The structural features of site 9 are highly similar in IV_Tris_ fibril structure presented here and the *ex vivo* MSA fibril structure published by Schweighauser *et al.* (4) [PDB: 6XYQ].

**Figure 6.**
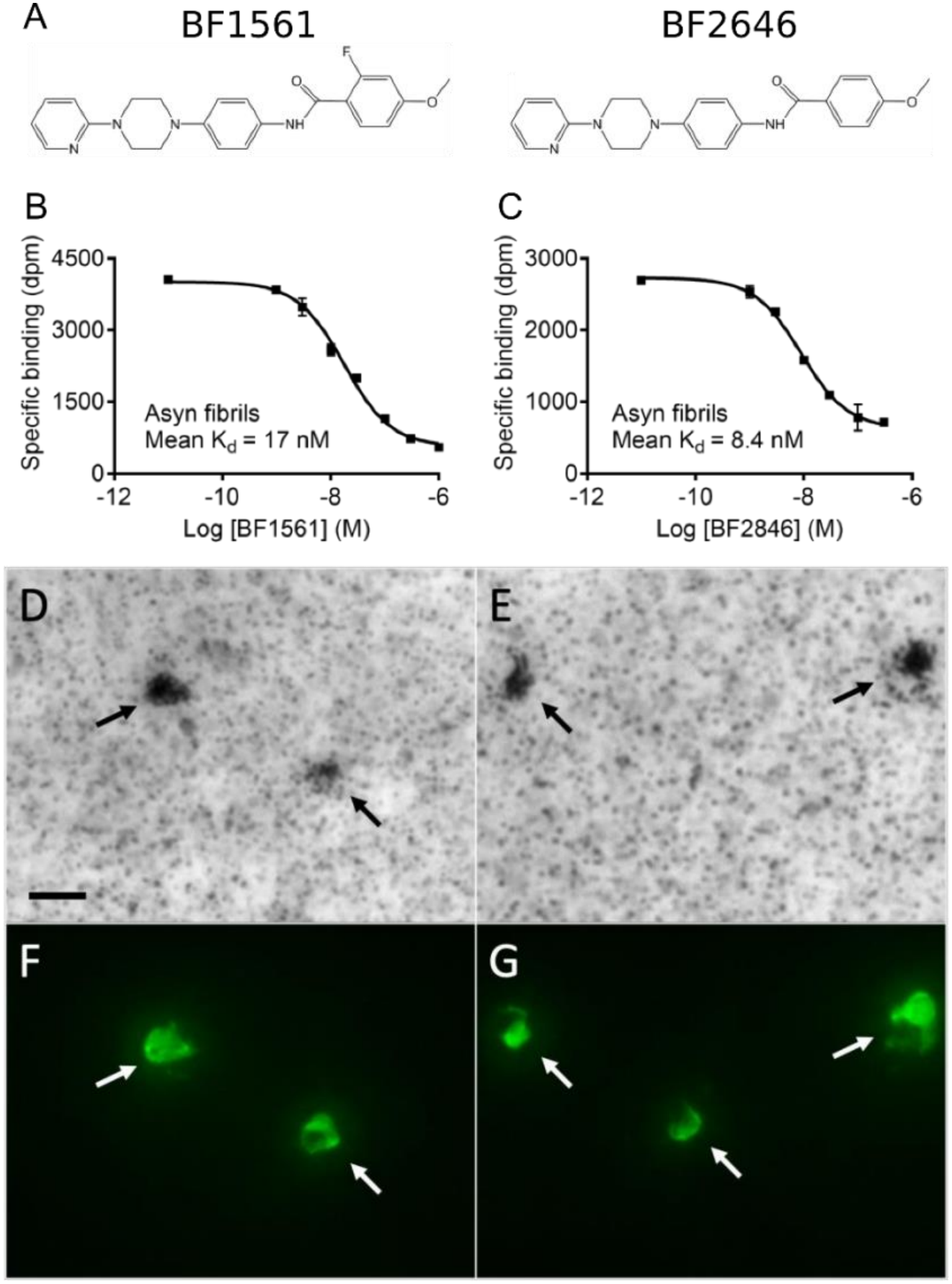
A) Structures of previously identified Asyn ligands BF1561 (left) and BF2646 (right). B-C) Homologous competition radioligand assays with IV_Tris_ fibrils indicate a K_d_ of 17 nM for BF1561 (B) and a K_d_ of 8.4 nM for BF2646 (C). D-G) Images obtained with nuclear emulsion autoradiography demonstrate that [^3^H]BF2646 binds to Asyn fibrils accumulating within glial cytoplasmic inclusion in MSA postmortem brain tissue. Dark grains in D and E (black arrows) identify radioligand binding by nuclear emulsion, which co-localizes with GCI’s identified by immunofluorescent staining for phospho-Asyn shown in F and G for the same sections (white arrows). The scale bar in D represents 10 micrometers.

After observing that both ligands showed high affinity to IV_Tris_ fibrils, we used nuclear emulsion autoradiography to further validate whether radioligand BF2646 can specifically detect Asyn fibrils accumulating in glial cytoplasmic inclusions (GCI) in human postmortem MSA brain tissue. Postmortem brain tissue sections from MSA tissue were incubated sequentially with anti-phospho-Asyn antibody followed by autoradiography with [^3^H]BF2646 radioligand and then dipped in a nuclear emulsion preparation. After development of the nuclear emulsion, we observed dense accumulation of silver halide crystals on the MSA sections incubated with [^3^H]BF2646. These dark silver grains co-localized with the GCIs identified with fluorescent anti-phospho-Asyn antibody staining (green) (Figure 6D-G). These results confirmed that [^3^H]BF2646 binds specifically to the GCIs present in human MSA postmortem tissue, the in vivo target of a MSA PET tracer. Thus, IV_Tris_ fibrils can be used as a screening tool to identify and optimize high affinity ligands for MSA Asyn fibrils. This can be followed by confirmation of GCI engagement using nuclear emulsion autoradiography with postmortem MSA tissue sections.

## Discussion

Here, we outline a procedure for combining SSNMR and CryoEM to resolve the high-resolution structure of an ASyn polymorph that shares structural features with previously determined *in vitro* fibrils but contains an extended N-terminal β-strand. Structure determination by either method alone was complicated by variable local resolution in the EM density map resulting in low-confidence modeling of residues 22-48 within this ordered stretch, and by peak overlap and chemical shift degeneracy in the NMR data resulting from additional, structured KTKEGV repeats. Significant time devoted to manual analysis through either technique could have ultimately led to the same final structure, but our workflow illustrates the synergy and complimentary power of utilization of both techniques in tandem. The lack of a clear, ordered protofilament interface, for example, would have allowed NMR to potentially solve the structure of a single, ordered fibril core, but understanding the higher-order structural features and C2 symmetric two-protofilament structure was significantly enhanced by the incorporation of both datasets. The C2 symmetry observed between protofilaments appears primarily unique to structures which lack an ordered interface, most likely due to interdigitation that must occur to enforce energetically favorable contacts along the interface while also retaining the 4.8 A rise between monomers in a given protofilament (52) . The EM density map does display additional, low resolution stretches of proteinaceous density bordering K23-E28 disconnected from the core density. This may represent a β-strand comprised of additional residues in the amphipathic N-terminus or acidic C-terminus. During Xplor-NIH calculations, residues extending into the N-terminus were modeled and allowed a cross-correlation energy term with the density map (Figure 4A); however, RMSD analysis of the final structure bundle did not produce any meaningful homogeneity within this region. If these ordered residues are derived from the opposite protofilament, presumably with an intervening stretch of disordered residues, they may serve to stabilize the symmetric two protofilament structure; however, no proteinaceous density was observed within the interfacial region nor were any NMR assignments made outside of residues 24-97.

The use of SSNMR distance restraints to guide model building initially only required a few unambiguous contacts to accurately model the backbone of residues 22-48 into the density as outlined in Figure 2. Once these contacts were satisfied in Coot model building, an iterative approach was taken whereby additional ordered residues observed in the CryoEM data were used to guide atomistic assignment. For example, knowledge that G25-V26-A27-E28 should be within the ordered core of these fibrils allowed us to focus our attention on remaining, unassigned signals in the NMR data and assign these residues. An issue commonly faced in NMR assignment and exacerbated by the presence of multiple KTKEGV repeats in synuclein is the degeneracy of specific assignment stretches. Many of the Lys, Glu and Val residues in Asyn share similar carbon chemical shifts, particularly because the β conformation of fibrils limits the range of possible chemical shift values for Cα and Cβ carbons. This problem is less pronounced in systems which have diversity in secondary structural elements, but the complexity of assignment scales with the size of the asymmetric unit. In this sense, the strategy employed here is generalizable to other protein systems where limited resolution or significant overlap in some spectral regions obstructs structure determination through CryoEM or NMR alone.

Xplor-NIH emerged as the program of choice for integrated structural refinement for several reasons. First, the program easily allows incorporation of data from multiple sources in each calculation. Refinement against both SSNMR and CryoEM data was as simple as establishing an energy term for a cross correlation of the ordered region to the density, and another for distance restraints from a series of NMR experiments. Second, the ability to perform automated assignment through PASD proved to be exceptionally valuable for the same reasons mentioned above. Disambiguation of cross peaks with many assignment possibilities represents a significant obstacle to manual analysis, particularly in systems with repeated residue sequences, variable order parameters, and regions of local heterogeneity. Finally, the 3D broadband carbon correlation spectra we collected yielded more than 10,000 off-diagonal cross peaks: simply too many to assign manually. PASD can effectively filter these large peak lists to first include only assignments that are self-consistent across multiple spectra, then disambiguate highly degenerate assignment possibilities through Monte Carlo sampling of each possibility, ultimately resulting in a list of highly confident assignments which define the tertiary fold.

The structure presented here as well as many other *in vitro* Asyn structures represent a class of folds which all contain the motif termed the Greek key (14). This motif has also been observed in fibrils extracted from patient tissue in cases of MSA (4). The significant degree of overlap between these structures gives credence to the utilization of *in vitro* preparations when developing diagnostic tools and treatments for synucleinopathies. The Greek key itself represents a high-affinity binding site for small molecule imaging ligands whose development enables earlier diagnosis and initiation of treatment in individuals afflicted with MSA: a synucleinopathy that has been shown to exhibit the Greek key fold in *ex vivo* patient samples (4). While the preparation studied here does not reproduce binding sites on the N-terminus, site 9 embedded within the Greek key can still be probed, and understanding the interaction of small molecules within this site will prove valuable in differentiating between Parkinson’s Disease, Lewy Body Dementia, and MSA as this motif is notably absent in cases of the latter two neurodegenerative diseases (5, 6). This binary method of disease differentiation may ultimately allow for rapid, binary diagnosis of synucleinopathies.

## Materials and Methods

### Sample Preparation

Alpha synuclein monomer was recombinantly expressed according to previously published protocols (53). Briefly, a plasmid encoding the full-length ASyn sequence was transformed into BL21 DE3 *E. coli* cells, cells were cultured in LB media, and protein expression was initiated at an OD 600 of 1.2 and allowed to continue for 16 hours. Expression was initiated at an OD 600 of 1.2 and allowed to continue for 16 hours. Purification was performed by first lysing the *E. coli* in buffer containing 50 mM NaOH and 0.1% Triton. Cell debris and precipitate was centrifuged into a pellet and discarded. DNAse was added to remove unwanted nucleic acid polymers, and the solution was subjected to heat shock at 100 C for 15 minutes, followed by an ice bath for another 15 minutes. The solution was again centrifuged to remove insoluble aggregates, and the supernatant was passed through a 0.45 um filter. Anion exchange chromatography and gel-filtration were performed on the soluble fraction, yielding pure ASyn monomer as confirmed by gel electrophoresis and MALDI-TOF mass spectrometry.

Fibrils were prepared according to Bagchi *et al.* (2013). For uniformly ^13^C, ^15^N isotopically labeled SSNMR samples, fibril seeds were generated according to the above protocol. Then, uniformly labeled monomer was added to the suspension of fibril seeds and amplification was carried out in 50mM Tris-HCl buffer and 100mM NaCl, pH 7.6.

### Preparation of Asyn fibrils in Tris buffer (IV_Tris_ fibrils) for CryoEM

Asyn fibrils were generated as described previously (6, 54, 55). Briefly, 1.5 ml of 2 mg/ml natural abundance Alpha-synuclein monomer was incubated in 20 mm Tris-HCl, pH 8.0, 100 mm NaCl buffer for a total of 72h at 37 °C with shaking at 1000 rpm in a Thermomixer (Eppendorf). For preparation of fibrils for vitreous freezing, assembled Asyn fibrils were loaded onto Amicon® Ultra Centrifugal Filter units (100 kDa MWCO, Catalog UFC510024, EMD Millipore) and spun according to manufacturer instructions to remove unincorporated Asyn monomer and further exchange the fibrils into 20 mM HEPES, 100 mM NaCl.

### CryoEM Data Collection and Analysis

3 μL of sample was applied to glow-discharged Quantifoil R2/2 copper grids. Grids were blotted for 2s at 100% humidity and flash frozen in liquid ethane using a Vitrobot Mark IV (Thermo Fisher Scientific). Grids were then transferred to a Titan Krios cryo-electron microscope (Thermo Fisher Scientific) operating at 300 kV with a K2 Summit direct electron detector (Gatan) and a GIF Bioquantum energy filter with a slit width of 20 eV. Movies were recorded in super-resolution mode at a nominal 105kx magnification, corresponding to a super-resolution and a physical pixel size of 0.55 Å and 1.1 Å, respectively. Each movie was recorded for 6.3 s over 36 frames with a total dose of 51.5 e^-^/ Å^2^. The applied defocus values ranged from -1 to -2.5 μm.

CryoEM helical processing was carried out with Relion 3.0 (17). Movies were corrected for beam-induced motion with MotionCorr2 with dose weighting applied (56), then defocus values of the resulting micrographs were estimated with Gctf (57). Filaments were manually picked, and segments were extracted using a 250-pixel box size with a 25-pixel inter-box distance. 72,129 segments were extracted from 4,240 filaments from 1,246 selected micrographs. 2D classification was carried out with a regularization value of T = 2, and 2D class averaged with clear separation of β-strands were selected for further processing (71,702 segments). From the distance node-to-node measured during picking (110 nm) and the distance of reciprocal pixels between the equator and the first layer line measured during Fourier-Bessel Analysis, initial rise and twist values were estimated to be 4.82 Å and -0.63°, respectively. A 40 Å low-pass filtered cylinder generated from the Relion helix toolbox was used as an initial model for 3D classification with 2 classes, T=4, C2 applied symmetry, and searches for optimized rise and twist values. The angular sampling interval was initially set to 3.7° for the first 25 iterations, then was decreased to 1.8° for the following 15 iterations and 0.9° for the final 20 iterations. The well-resolved class containing 37,335 segments underwent further refinement (CTF refinement, and Bayesian polishing, 3D auto-refinement), resulting in a 3.67 Å helical reconstruction with a 4.827Å rise and -0.604° twist. Post-processing with a soft-edge mask and an estimated map sharpening B-factor of -51.5 Å resulted in a 3.1 Å map (0.143 FSC criterion). Local resolution was estimated using Relion.

### Preparation of isotopically labeled Asyn for SSNMR

Monomeric alpha synuclein and fibrils were prepared according to published methodology (38). Briefly, BL21(DE3) *E. coli* containing the pET28a-AS were grown in Studier medium M containing 2 g/L [^13^C] glucose, 3 g/L [^15^N] ammonium chloride, and 10 mL/L [^13^C, ^15^N] Bioexpress (Cambridge Isotope Laboratories, Inc., Tewksbury, MA). The cell lysis, heat denaturation, and ammonium sulfate precipitation was performed as described (53). The precipitated α-syn protein was subjected to anion exchange and gel filtration. Fractions containing α-syn were pooled and stored at a concentration of about 1 mg/mL at 4 °C until use.

Protein was then concentrated to 15 mg/mL and stored quiescent at 4 °C during each addition described here. Prior to each addition, the monomer was filtered using an Amicon Ultra centrifugal filter unit with a 50 kDa nominal molecular weight limit (EMD Millipore). The seed fibrils were produced using natural-abundance α-syn monomer as described (34). The fibrils were amplified by addition of uniformly ^13^C, ^15^N-labeled α-syn monomer in a 1:1 ratio by volume. The tubes were then vortexed and incubated for 24 h at 37 °C with 200 rpm shaking. This process of adding fresh monomer, vortexing, and incubating was repeated a total of eight times. Following the final addition, the samples were incubated for 3 weeks. The seeds were prepared in 20 mM Tris–HCl and the amplification was performed in 50 mM Tris–HCl. After incubation, the fibrils were harvested by ultracentrifugation, washed with ultrapure water, dried under a gentle stream of nitrogen gas, packed in a 3.2 mm limited speed rotor (Agilent Technologies, Santa Clara, CA), and rehydrated with water, as described.

### Solid-State NMR Spectroscopy and Data Analysis

Magic-angle spinning (MAS) SSNMR experiments were carried out at 17.6 T (750 MHz ^1^H frequency) using Varian (Walnut Creek, CA) VNMRS spectrometers. Spinning was controlled with a Varian MAS controller to 12,500 +/- 10 Hz. The VT gas was set to a temperature of 0 °C. The 17.6 T magnet was equipped with a Varian 3.2 mm Balun probe tuned to ^1^H-^13^C-^15^N triple resonance mode with pulse widths of 2.3 µs for ^1^H, 2.2 µs for ^13^C, and 4.6 µs for ^15^N. All experiments utilized ^1^H-^13^C or ^1^H-^15^N tangent ramped CP (58) for initialization of lower-gamma nuclei polarization with SPINAL (59) decoupling for ^1^H and WALTZ (60) decoupling on ^13^C and ^15^N during evolution and acquisition periods for NC, NCC, and CNC type experiments. The 17.6 T magnet was also equipped with a Balun 3.2 mm probe tuned to ^1^H-^13^C double resonance mode with pulse widths of 2.75 µs for ^1^H, 2.0 µs for ^13^C. All experiments utilized ^1^H-^13^C tangent ramped CP with SPINAL decoupling for ^1^H and WALTZ decoupling on ^13^C during evolution and acquisition periods for CC and CCC type experiments. Homonuclear mixing was performed using DARR (44); and water suppression was done using MISSISSIPPI (61).

Experiments carried out at 21.1 T (900 MHz GHz) used a Bruker NEO spectrometer and a BlackFox 1.6 mm HXY probe tuned to ^1^H-^13^C-^15^N triple resonance mode. Spinning was controlled with a Phoenix MAS controller set to 20 kHz and the VT gas was set to a temperature of 0 °C.

Chemical shifts were externally referenced to the downfield ^13^C peak of adamantane at 40.48 ppm (62). NUS schedules using biased exponential sampling were prepared using the nus-tool (63) application in NMRbox (64). Data conversion and processing was done with NMRPipe (65). NUS data was first expanded with the nusExpand.tcl script in NMRPipe, converted, and processed using the built-in SMILE reconstruction function (66). Peak picking and chemical shift assignments were performed using NMRFAM-Sparky (49).

### Model Building and Refinement

Initial model building was performed in Phenix using only the CryoEM density map. This resulted in high confidence threading of residues 48-96 within the region of the map which exhibited highest local resolution. Initially, residues 27-48 were placed into the extended beta strand N-terminal density. This model was then used as a reference for analysis of the SSNMR data. Additional long-range distances were observed surrounding Y39 and used in another round of Phenix refinement to accurately model the backbone within this loop. The resulting model was fit into the EM density using Xplor-NIH (47) by first extracting the symmetric portion of a masked map using Phenix, then by randomly reorienting the atomic coordinates of the N-terminus until the energy term corresponding to a cross-correlation between atom position of the N, C’, CA, and CB atoms for residues 22-96 and the electron density map was minimized. This resulted in an ensemble of possible docked models with variable sidechain orientations, particularly in regions where the EM density did not uniquely define the rotamer state due to low resolution or structural heterogeneity. These structures were used as starting coordinates along with the density map as restraints for a PASD calculation, the specifics of which have been published previously (42). Briefly, peak lists from SSNMR experiments yielding long-range distance information were matched to the complete resonance list using a tolerance of 0.2 ppm with no maximum number of assignment possibilities per peak. Then, a network filter was applied which reduces the likelihood of peak assignments which are not self-consistent across multiple lists, or which do not have complimentary assignment possibilities to nearby atoms or residues. Following network analysis, the assignment lists and prior likelihoods were fed into Xplor-NIH as PASD energy terms, where the likelihood of an assignment dictates the likelihood it will be employed as a restraint. After two rounds of 500 individual simulated annealing calculations with Monte Carlo updating of peak assignments and summarization steps in between, the final likelihoods were used to extract peak assignments with > 90% likelihoods based on all simulated annealing calculations. These assignments were used in a final fold and refinement annealing calculation where the energy term coefficients were slowly ramped during folding and held at maximum or near-maximum values during refinement. The results of this refinement stage were used as the final atomic coordinates.

### BF1561 Docking Calculations

Ligand coordinates were generated by first building a model of BF1561 in Gaussian (51) and then subjected to geometry optimization using B3LYP theory and 6-31G(d) basis set with GD3BJ empirical dispersion without solvation. Molecular docking calculations were performed with AutoDock4 using GPU acceleration (50). The lowest energy structure from joint refinement was used as the initial receptor coordinates. Both ligand and receptor files were prepared with Meeko (67). A grid box of 67 x 75 x 64 points was generated based on the region surrounding residues G86-D98 with a spacing of 0.375 Å between points. A padding of 2 Å was allowed for the X and Y dimensions while the Z dimension was capped at the fibril structure. Residues I88, F94, and K96 were allowed complete rotational and translational flexibility during the docking calculations as were all rotatable bonds on the ligand. AutoGrid4 (68) was used to generate all necessary input files for AutoDock. AutoDock calculations were performed with the asymptotic heuristics evaluation limit set to 10000000 and the number of Lamarckian Genetic Algorithm using ADADELTA gradient-based search (69) runs set to 50 – all other parameters were left as their defaults. After completion, the best energy reported was -30.52 kcal/mol and this binding pose was used for figure generation.

### Radioligand Binding Assays

Homologous competitive binding assays with radioligands [^3^H]1561 and [^3^H]2846 were performed according to procedure described (31). Binding mixtures consisting of 2 nM radioligands and fixed concentrations of alpha-synuclein fibrils were incubated in 96 well plates with increasing concentrations of cold radioligands (0-300 nM) for 2 hours at 37 °C with 1000 rpm shaking. The reactions were set up in 150 ul and 30 mM Tris-HCL pH 7.4, 0.1% BSA was used as buffer. After incubation, bound and free radioligand were separated by vacuum filtration through 1.0 μm glass fiber filters in 96-well filter plates (Millipore), followed by three washes with cold assay buffer. Filters containing the bound ligand were removed and then mixed with 150 μL of Optiphase Supermix scintillation cocktail (PerkinElmer). Filters were counted on a MicroBeta counter after overnight incubation. All data points were performed in triplicate. Data were analyzed using Graphpad Prism 7 software to obtain EC50 values by fitting the data to the equation Y = bottom + (top – bottom)/(1 + 10(x–logEC50)). K_i_ values were calculated from EC50 values using the equation K_i_ = EC50/(1 + [radioligand]/K_d_).

### Autoradiography

Frozen postmortem PD brain tissue samples were sectioned on a cryostat at 16 μm and mounted onto glass slides and stored at -80° C. To quench lipofusin autofluorescence, slides were incubated in 1X TrueBlack (Biotium) in 70% EtOH. Slides were incubated sequentially with anti-phospho-Asyn (S129) antibody (p-syn/81A, BioLegend) and Alexa Fluor 488 goat anti mouse secondary antibody to immunostain glial cytoplasmic inclusions. Slides were then incubated in 15 nM [^3^H]4i diluted in 30 mM Tris-HCl, pH 7.4 for 2 hours at 37°C. The slides were washed in 30 mM Tris-HCl, pH 7.4 for 1 minute, 50% ethanol/30 mM Tris-HCl, pH 7.4 for 1 minute, 30% ethanol/30 mM Tris-HCl, pH 7.4 for 1 minute, 30 mM Tris-HCl, pH 7.4 for 1 minute, and MQH2O for 1 second. The slides were allowed to completely air dry in a fume hood. To obtain high resolution autoradiographic information, the slides were dipped in autoradiography emulsion (Carestream Type NTB) and incubated in the dark for 4 days. The slides were developed in Ilford Phenisol Developer for 4 minutes, 200 mL of 1% acetic acid for 2 minutes, 200 mL of 1:4 Ilford Hypam Fixer for 4 minutes, and 200 mL of MQH2O for 4 minutes (2x). The slides were allowed to completely air dry in the fume hood before a coverslip was applied with Fluoromount-G Mounting Medium. Photomicrographs of fluorescent antibody staining and tritium activated silver grains were obtained on a Nikon Eclipse TE2000-U Inverted Fluorescence Microscope (Nikon, Tokyo, Japan) microscope using fluorescence and brightfield/monochrome light, respectively.

## Acknowledgments

Support for this work was provided by grants from the Michael J. Fox Foundation, NIH grants NS110436 and GM136463. C.D.S. was supported by the Intramural Research Program of the National Institute of Diabetes and Digestive and Kidney Diseases, National Institutes of Health.

## Data Availability

The atomic coordinate file for the structure presented here is being held for publication (PDB ID: 36OS). The EM data will be deposited to the EMDB under accession code EMD-77729.

