## Supplemental Information for "Integrated CryoEM and Solid-State NMR Structure of a Disease-Relevant Alpha-Synuclein Fibril"

(Co-authors listed in alphabetical order by last name)

(1) Department of Biochemistry, University of Wisconsin-Madison, Madison, WI, 53706, USA.

(2) Department of Pathology and Immunology, Washington University School of Medicine, St. Louis, Missouri, USA.

(3) Department of Neurology and Hope Center for Neurological Disorders, Washington University School of Medicine, St. Louis, MO, 63110, USA

(4) Computational Biomolecular Magnetic Resonance Core, National Institute of Diabetes and Digestive and Kidney Diseases, National Institutes of Health, Bethesda, MD, 20892, USA

(5) Department of Biophysics and Computational Biology, University of Illinois Urbana-Champaign, Urbana, IL, 61801, USA

*Elizabeth R. Wright, Paul T. Kotzbauer

[†]These authors contributed equally to this work

**Email:** kotzbauerp@wustl.edu


**This PDF file includes:**

Supporting text
Figures S1 to S4
Tables S1 to S4
SI References

### Figures

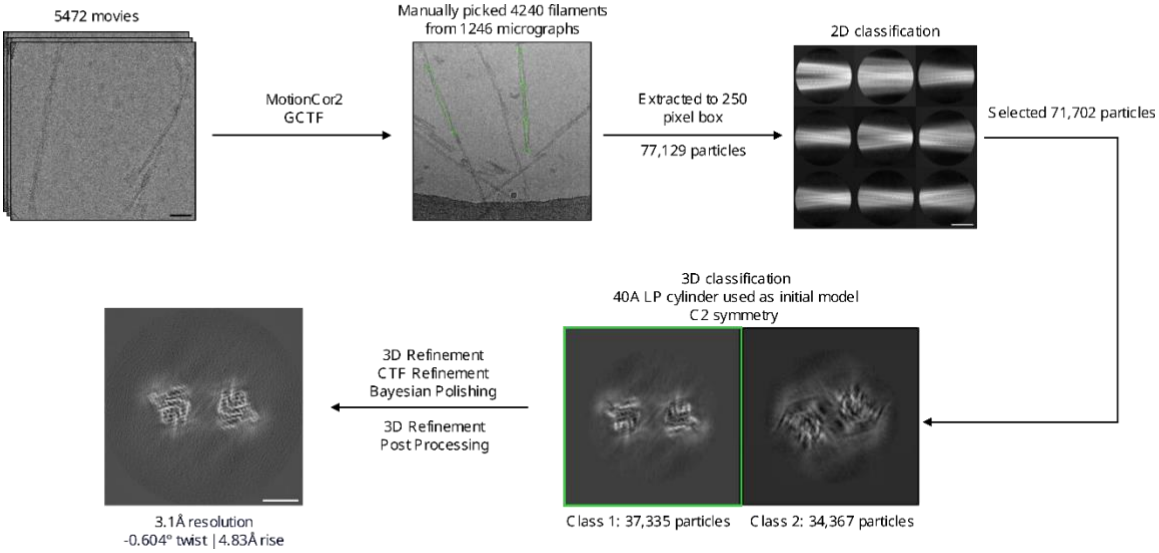


**Figure S1.** A complete graphical outline of the CryoEM workflow starting from unaligned movies and ending with the results of 3D refinement.

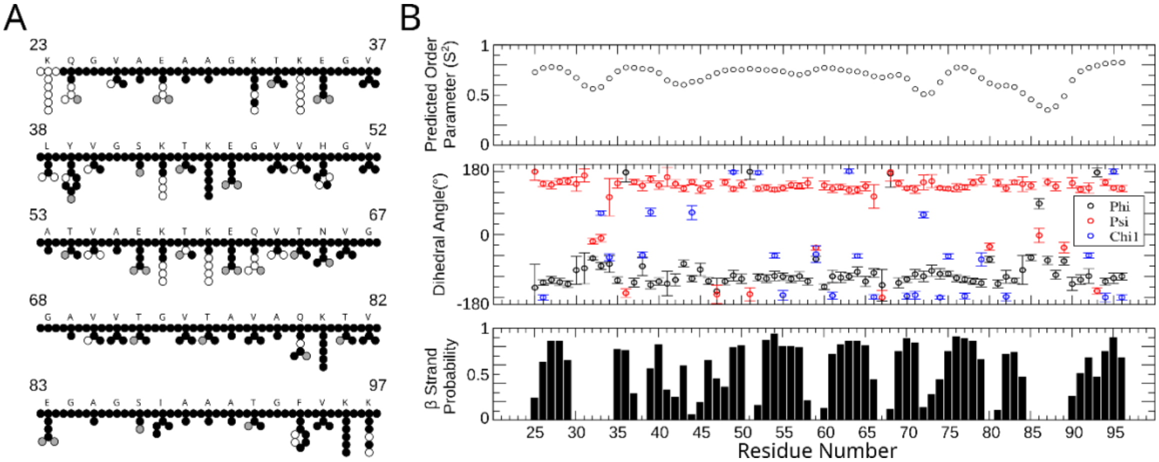


**Figure S2.** A) Completeness of backbone and sidechain assignments for residues 23-97. Assignment completeness for all backbone and sidechain $^{13}C$ and $^{15}N$ chemical shifts is ~95%. Assignments were made using NMRFAM-Sparky (1, 2). B) TALOS-N (3) derived order parameter, backbone dihedral angles, $\chi_1$ angles for select sidechain rotamers, and beta strand propensity on a per-residue basis.

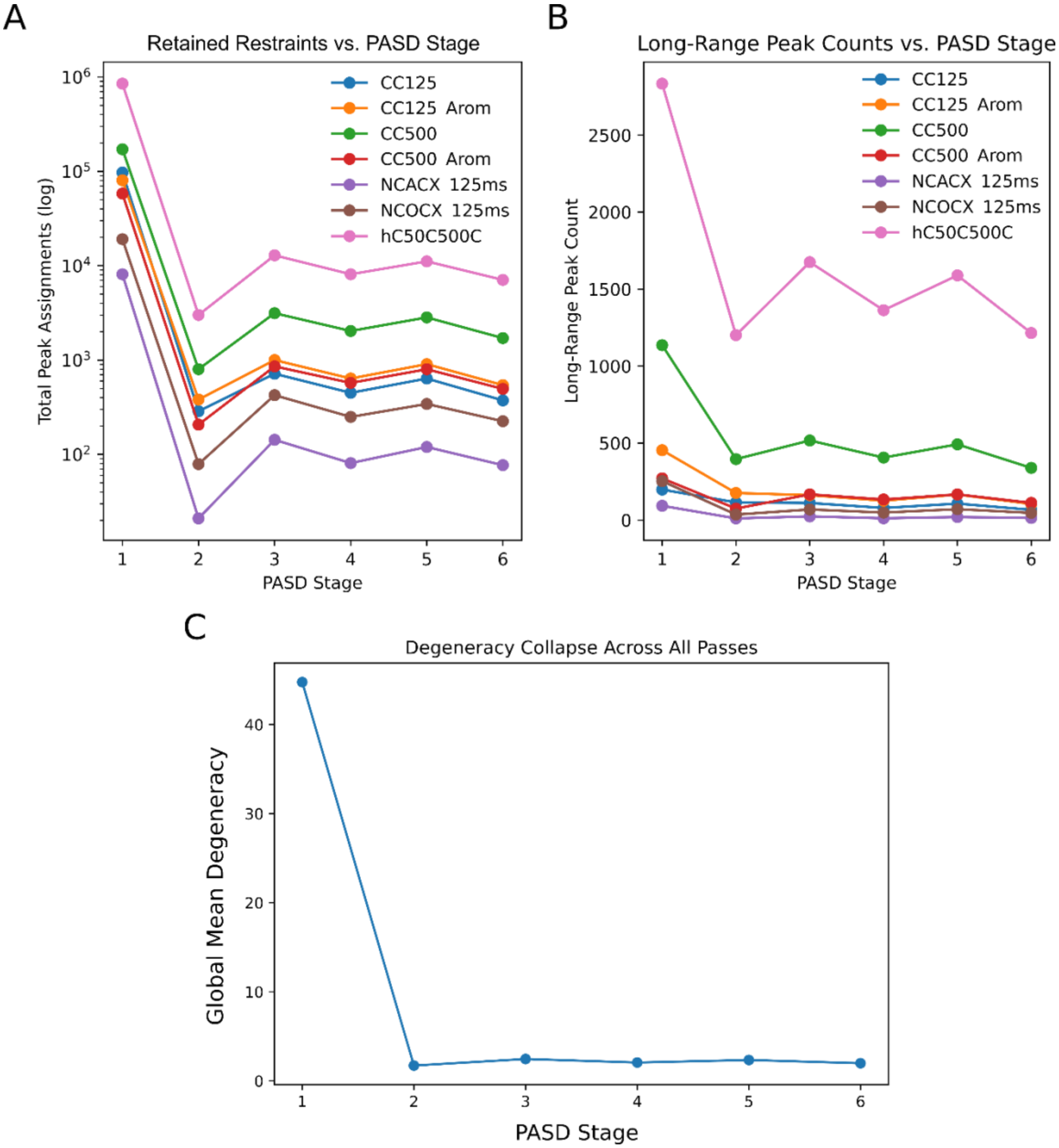


**Figure S3.** A) Total peak assignments as a function of PASD stage for each peak list used as input. PASD stage 1 refers to the Initial Matching, stage 2 - Network Filter, stage 3 - Pass 2, stage 4 - Pass3, stage 5 - Initial Fold, and stage 6 Pass 4 as outlined previously (4). B) Long-range peak count ($|i - j| > 5$) for each spectrum. C) Overall mean peak degeneracy as a function of PASD stage. The initial degeneracy is ~44.2 assignments/peak and decreases to a final mean degeneracy of ~ 1.9 assignments/peak.

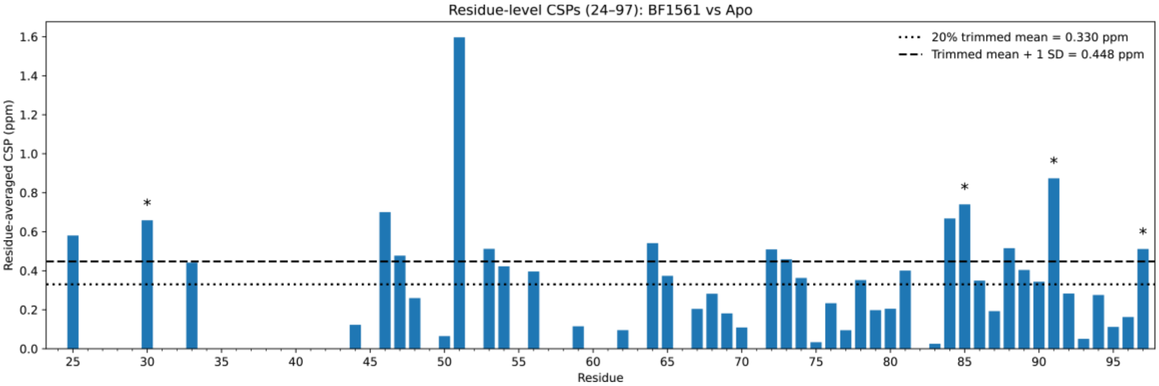


**Figure S4.** Chemical shift perturbation analysis of Apo versus BF1561-bound alpha-synuclein fibrils. CSPs were calculated using the formula: $\sqrt{(\Delta C_i)^2 + (0.8 \times \Delta N)^2}$ where $\Delta C_i$ is the average CSP for all assigned carbon atoms in the residue and sidechain. Asterisks indicate peaks which exhibited two sets of chemical shifts in the ligand-bound spectra. In these cases, the peak with the largest CSP was used for analysis.

### Tables

**Table S1.** SSNMR experiments performed on $IV_{Tris}$ samples both with and without BF1561

| No. | Sample state | Experiment | DARR Mixing Time | Field Strength | Data Collection Time | NUS |
| --- | --- | --- | --- | --- | --- | --- |
| **1** | Apo | 2D CX-CX | 50 ms | 750 MHz | 9 hrs | No |
| **2** | Apo | 2D N-CA | Not applicable | 750 MHz | 4 hrs | No |
| **3** | Apo | 2D CX-CX | 125 ms | 750 MHz | 50 hrs | No |
| **4** | BF1561-bound | 2D CX-CX | 50 ms | 900 MHz | 6 hrs | No |
| **5** | BF1561-bound | 2D N-CA | Not applicable | 900 MHz | 5 hrs | No |
| **6** | Apo | 2D CX-CX | 500 ms | 750 MHz | 24 hrs | No |
| **7** | Apo | 3D CX-CX-CX | 50 + 50 ms | 750 MHz | 158 hrs | 25% |
| **8** | Apo | 3D N-CA-CX | 50 ms | 750 MHz | 31 hrs | 25% |
| **9** | Apo | 3D CA-N-CO | Not applicable | 750 MHz | 5 hrs | 25% |
| **10** | Apo | 3D CA-N-co-CA | Not applicable | 750 MHz | 30 hrs | 25% |
| **11** | Apo | 3D N-CA-CX | 125 ms | 750 MHz | 29 hrs | No |
| **12** | Apo | 3D N-CO-CX | 125 ms | 750 MHz | 75 hrs | No |
| **13** | Apo | 3D N-CO-CX | 50 ms | 750 MHz | 5 hrs | 25% |
| **14** | Apo | 3D CX-CX-CX | 50 + 500 ms | 750 MHz | 168 hrs | 25% |
| **15** | Apo | 4D CA-N-CO-CA | Not applicable | 750 MHz | 133 hrs | 2.5% |

**Table S2.** Assigned chemical shifts and reported value errors. Chemical shifts and value errors are rounded to the nearest hundredth.

| **Residue** | **N** | **C**O | **C**A | **C**B | **Other assigned atoms** |
|---|---|---|---|---|---|
| Q24 | 123.95 ± 0.10 | 174.24 ± 0.10 | 54.34 ± 0.11 | 27.68 ± 0.10 | — |
| G25 | 114.36 ± 0.18 | 171.60 ± 0.05 | 45.16 ± 0.10 | — | — |
| V26 | 124.65 ± 0.25 | 172.89 ± 0.10 | 60.17 ± 0.08 | 36.29 ± 0.06 | CG1 21.00 ± 0.07 |
| A27 | 128.54 ± 0.06 | 174.86 ± 0.02 | 49.36 ± 0.13 | 22.92 ± 0.08 | — |
| E28 | 124.06 ± 0.25 | 173.07 ± 0.10 | 54.12 ± 0.16 | 36.16 ± 0.10 | — |
| A29 | 125.43 ± 0.24 | 175.90 ± 0.04 | 49.36 ± 0.07 | 24.36 ± 0.04 | — |
| A30 | 124.25 ± 0.09 | 174.54 ± 0.01 | 51.80 ± 0.07 | 17.46 ± 0.05 | — |
| G31 | 104.54 ± 0.09 | 175.72 ± 0.11 | 46.73 ± 0.07 | — | — |
| K32 | 119.38 ± 0.18 | 175.53 ± 0.02 | 57.59 ± 0.10 | 29.84 ± 0.09 | CE 42.33 ± 0.19; CG 26.89 ± 0.04 |
| T33 | 107.79 ± 0.07 | 175.55 ± 0.04 | 62.22 ± 0.07 | 69.19 ± 0.12 | CG2 23.56 ± 0.04 |
| K34 | 119.23 ± 0.10 | 173.65 ± 0.10 | 56.04 ± 0.03 | — | — |
| E35 | 126.22 ± 0.08 | 174.73 ± 0.04 | 53.89 ± 0.14 | 35.13 ± 0.23 | CD 184.02 ± 0.12; CG 37.23 ± 0.35 |
| G36 | 116.09 ± 0.20 | 171.69 ± 0.01 | 50.38 ± 0.07 | — | — |
| V37 | 121.76 ± 0.09 | 174.79 ± 0.08 | 58.94 ± 0.17 | 36.00 ± 0.06 | CG1 21.32 ± 0.14; CG2 20.56 ± 0.10 |
| L38 | 124.78 ± 0.09 | 173.56 ± 0.10 | 55.27 ± 0.01 | 38.59 ± 0.17 | CD 25.62 ± 0.04; CG 27.20 ± 0.11 |
| Y39 | 114.66 ± 0.28 | 173.28 ± 0.02 | 55.29 ± 0.27 | 41.30 ± 0.08 | CD1 132.96 ± 0.10; CE1 117.93 ± 0.10; CE2 116.04 ± 0.03; CG 129.48 ± 0.10; CZ 157.52 ± 0.06 |
| V40 | 117.56 ± 0.15 | 174.34 ± 0.03 | 60.48 ± 0.14 | 34.91 ± 0.08 | CG1 21.34 ± 0.10 |
| G41 | 114.21 ± 0.07 | 171.65 ± 0.03 | 45.12 ± 0.05 | — | — |
| S42 | 118.21 ± 0.14 | 175.07 ± 0.06 | 56.53 ± 0.09 | 66.92 ± 0.10 | — |
| K43 | 127.34 ± 0.13 | 176.11 ± 0.08 | 54.86 ± 0.15 | 32.95 ± 0.16 | CE 41.94 ± 0.10; CG 25.25 ± 0.20 |
| T44 | 119.51 ± 0.10 | 174.12 ± 0.02 | 58.17 ± 0.07 | 71.71 ± 0.08 | CG2 22.82 ± 0.07 |
| K45 | 123.74 ± 0.11 | 174.20 ± 0.07 | 56.13 ± 0.07 | 34.44 ± 0.12 | CD 32.65 ± 0.02; CE 41.52 ± 0.17; CG 26.78 ± 0.13; NZ 32.82 ± 0.00 |
| E46 | 124.46 ± 0.10 | 175.91 ± 0.08 | 53.61 ± 0.10 | 33.73 ± 0.09 | CD 182.50 ± 0.19; CG 35.17 ± 0.09 |
| G47 | 117.36 ± 0.08 | 173.67 ± 0.05 | 48.84 ± 0.11 | — | — |

| | | | | | |
|---|---|---|---|---|---|
| V48 | 116.80 ± 0.07 | 174.15 ± 0.06 | 59.34 ± 0.08 | 37.94 ± 0.07 | CG1 23.83 ± 0.02; CG2 22.53 ± 0.03 |
| V49 | 127.07 ± 0.07 | 173.10 ± 0.02 | 61.55 ± 0.08 | 33.81 ± 0.02 | CG1 22.52 ± 0.03 |
| H50 | 131.82 ± 0.07 | 174.85 ± 0.05 | 54.63 ± 0.04 | 34.39 ± 0.07 | CD2 117.06 ± 0.10; CE1 138.22 ± 0.04; CG 137.06 ± 0.06 |
| G51 | 112.32 ± 0.06 | 171.00 ± 0.05 | 49.54 ± 0.08 | — | — |
| V52 | 126.37 ± 0.07 | 174.32 ± 0.05 | 61.33 ± 0.07 | 34.24 ± 0.07 | CG1 21.16 ± 0.02; CG2 20.46 ± 0.07 |
| A53 | 130.96 ± 0.12 | 175.66 ± 0.07 | 49.82 ± 0.10 | 23.34 ± 0.04 | — |
| T54 | 122.00 ± 0.12 | 172.59 ± 0.04 | 61.58 ± 0.06 | 71.36 ± 0.04 | CG2 21.28 ± 0.08 |
| V55 | 127.43 ± 0.04 | 173.92 ± 0.14 | 61.05 ± 0.10 | 34.62 ± 0.21 | — |
| A56 | 127.26 ± 0.15 | 174.73 ± 0.10 | 49.75 ± 0.07 | 22.04 ± 0.10 | — |
| E57 | 122.88 ± 0.13 | 176.51 ± 0.10 | 54.29 ± 0.10 | 33.83 ± 0.10 | CD 182.45 ± 0.10; CG 35.96 ± 0.10 |
| K58 | 122.71 ± 0.05 | 176.23 ± 0.05 | 53.43 ± 0.02 | 36.30 ± 0.08 | CG 25.84 ± 0.05 |
| T59 | 122.46 ± 0.16 | 173.96 ± 0.16 | 67.09 ± 0.17 | — | CG2 22.66 ± 0.02 |
| K60 | 120.54 ± 0.07 | 173.16 ± 0.01 | 55.54 ± 0.05 | 35.47 ± 0.04 | — |
| E61 | 128.61 ± 0.08 | 173.66 ± 0.01 | 54.22 ± 0.09 | 31.57 ± 0.14 | CD 182.89 ± 0.10; CG 35.28 ± 0.03 |
| Q62 | 128.00 ± 0.08 | 173.51 ± 0.01 | 54.09 ± 0.06 | 32.85 ± 0.41 | — |
| V63 | 126.23 ± 0.11 | 174.97 ± 0.09 | 61.01 ± 0.02 | 34.96 ± 0.10 | — |
| T64 | 126.81 ± 0.18 | 172.48 ± 0.05 | 62.23 ± 0.09 | 69.27 ± 0.09 | CG2 21.44 ± 0.27 |
| N65 | 125.16 ± 0.05 | 172.46 ± 0.09 | 51.68 ± 0.06 | 43.26 ± 0.15 | CG 174.84 ± 0.20; ND2 115.43 ± 0.06 |
| V66 | 127.20 ± 0.20 | 177.61 ± 0.06 | 60.57 ± 0.05 | 32.92 ± 0.02 | CG1 21.25 ± 0.02; CG2 20.51 ± 0.10 |
| G67 | 111.26 ± 0.21 | 172.36 ± 0.05 | 46.52 ± 0.07 | — | — |
| G68 | 102.40 ± 0.09 | 172.17 ± 0.03 | 43.30 ± 0.08 | — | — |
| A69 | 126.44 ± 0.10 | 175.23 ± 0.04 | 50.27 ± 0.03 | 23.42 ± 0.08 | — |
| V70 | 120.81 ± 0.10 | 174.31 ± 0.02 | 60.03 ± 0.06 | 35.81 ± 0.08 | CG1 21.48 ± 0.10 |
| V71 | 126.56 ± 0.04 | 176.29 ± 0.07 | 60.88 ± 0.03 | 35.38 ± 0.03 | CG1 22.09 ± 0.01; CG2 20.73 ± 0.00 |
| T72 | 114.80 ± 0.08 | 175.21 ± 0.05 | 59.46 ± 0.09 | 69.40 ± 0.09 | CG2 21.98 ± 0.00 |
| G73 | 108.63 ± 0.23 | 173.71 ± 0.11 | 43.91 ± 0.11 | — | — |
| V74 | 124.43 ± 0.14 | 175.04 ± 0.07 | 61.32 ± 0.06 | 34.89 ± 0.05 | CG1 21.25 ± 0.01; CG2 19.44 ± 0.04 |

| | | | | | |
|---|---|---|---|---|---|
| T75 | 127.61 ± 0.10 | 172.01 ± 0.05 | 61.74 ± 0.06 | 70.38 ± 0.04 | CG2 21.31 ± 0.05 |
| A76 | 130.13 ± 0.08 | 174.10 ± 0.06 | 49.72 ± 0.06 | 21.25 ± 0.05 | — |
| V77 | 123.84 ± 0.06 | 172.72 ± 0.06 | 60.59 ± 0.07 | 35.85 ± 0.04 | CG1 21.27 ± 0.06; CG2 20.38 ± 0.04 |
| A78 | 130.10 ± 0.07 | 176.02 ± 0.04 | 49.84 ± 0.06 | 25.01 ± 0.06 | — |
| Q79 | 120.33 ± 0.10 | 176.43 ± 0.09 | 52.35 ± 0.05 | 32.87 ± 0.05 | CD 177.55 ± 0.03; NE2 111.41 ± 0.05 |
| K80 | 122.87 ± 0.14 | 175.82 ± 0.06 | 60.43 ± 0.17 | 32.79 ± 0.16 | CD 31.40 ± 0.11; CE 42.24 ± 0.06; CG 26.62 ± 0.12; NZ 33.80 ± 0.00 |
| T81 | 112.70 ± 0.17 | 173.54 ± 0.05 | 60.80 ± 0.12 | 72.14 ± 0.05 | CG2 22.46 ± 0.05 |
| V82 | 125.67 ± 0.06 | 174.60 ± 0.03 | 61.27 ± 0.04 | 34.10 ± 0.03 | CG1 21.85 ± 0.10; CG2 20.44 ± 0.10 |
| E83 | 125.97 ± 0.10 | 174.95 ± 0.03 | 53.58 ± 0.07 | 34.24 ± 0.13 | CD 183.43 ± 0.06; CG 36.04 ± 0.01 |
| G84 | 112.42 ± 0.22 | 173.46 ± 0.09 | 45.06 ± 0.08 | — | — |
| A85 | 131.27 ± 0.13 | 179.24 ± 0.14 | 53.34 ± 0.07 | 18.42 ± 0.07 | — |
| G86 | 110.80 ± 0.09 | 173.53 ± 0.11 | 46.68 ± 0.09 | — | — |
| S87 | 115.46 ± 0.07 | 173.44 ± 0.06 | 58.66 ± 0.10 | 64.68 ± 0.08 | — |
| I88 | 121.43 ± 0.08 | 175.43 ± 0.08 | 60.00 ± 0.04 | 40.45 ± 0.09 | CD1 13.58 ± 0.08; CG1 27.42 ± 0.10; CG2 17.51 ± 0.05 |
| A89 | 129.25 ± 0.06 | 176.73 ± 0.05 | 54.86 ± 0.06 | 18.74 ± 0.05 | — |
| A90 | 123.24 ± 0.10 | 174.44 ± 0.07 | 51.22 ± 0.05 | 21.04 ± 0.06 | — |
| A91 | 127.59 ± 0.09 | 175.37 ± 0.05 | 49.57 ± 0.07 | 23.08 ± 0.10 | — |
| T92 | 125.62 ± 0.08 | 174.45 ± 0.05 | 60.92 ± 0.04 | 69.79 ± 0.05 | CG2 21.83 ± 0.02 |
| G93 | 114.61 ± 0.09 | 169.83 ± 0.05 | 47.38 ± 0.06 | — | — |
| F94 | 126.33 ± 0.10 | 173.63 ± 0.04 | 54.38 ± 0.09 | 45.81 ± 0.05 | CD 132.26 ± 0.02; CE 129.78 ± 0.10; CG 137.84 ± 0.09; CZ 129.30 ± 0.07 |
| V95 | 127.79 ± 0.14 | 171.22 ± 0.07 | 61.07 ± 0.06 | 34.87 ± 0.04 | CG1 22.54 ± 0.10; CG2 20.56 ± 0.09 |
| K96 | 133.05 ± 0.12 | 173.11 ± 0.13 | 54.83 ± 0.10 | 38.13 ± 0.03 | CD 31.06 ± 0.10; CE 41.80 ± 0.06; CG 25.71 ± 0.04; NZ 29.24 ± 0.02 |
| K97 | 129.88 ± 0.11 | 174.86 ± 0.10 | 54.13 ± 0.05 | 35.01 ± 0.10 | CE 42.08 ± 0.10; CG 33.30 ± 0.10 |

**Table S3.** Unambiguous SSNMR restraints used to generate initial model

| Residue 1 | Atom(s) | Residue 2 | Atom(s) |
| --- | --- | --- | --- |
| A30 | CB | H50 | CE1 / CD2 |
| S42 | CB | Y39 | CE* / CD* |
| G31 | CA | H50 | CD2 |
| A78 | CA | E46 | CA |
| A78 | CA | K80 | CE |
| A78 | CA | V48 | CB |
| G47 | CA | K45 | CA / CB |
| G47 | CA | A78 | CB |
| A30 | CB | V52 | CB |
| A29 | CA | H50 | CA |
| A29 | CB | K32 | CE |

**Table S4.** PASD parameters used in Xplor-NIH automated assignment calculations

| | PASS 2 | PASS 3 | PASS 4 |
| --- | --- | --- | --- |
| *High temperature phase I* | | | |
| Duration (ps) | 20 | 50 | 50 |
| $k_{\text{lin}}$ (kcal/mol/Å) | 1 | 0 | 0 |
| $k_{\text{quad}}$ (kcal/mol/$Å^2$) | 0 | 3 | 3 |
| $k_{\text{repul}}$ (kcal/mol/Å) | 5 | 5 | 5 |
| $\Delta r_c$ (Å) | $\infty$ | $\infty$ | $\infty$ |
| $w_p$ | 1 | 1 | 1 |
| Number of NOE re-evaluations | 64 | 64 | 64 |
| Number of MC steps | 25 | 25 | 25 |
| $k_{\text{nb}}$ (kcal/mol/$Å^4$) | 0 | 0.004 | 0.004 |
| $s_{\text{nb}}$ | | 1.2 | 1.2 |
| Nonbonded interactions | None | Cα-Cα only | Cα-Cα only |
| $k_{R\text{gyr}}$ (kcal/mol/$Å^3$) | 0.001 | 0.001 | 0.001 |
| $k_{\text{dihed}}$ (kcal/mol/$\text{radians}^2$) | 200 | 10 | 10 |
| $k_{\text{tDB}}$ (kcal/mol) | 0.002 | 0.002 | 0.002 |
| *High temperature phase II* | | | |
| Duration (ps) | 60 | | |
| $k_{\text{lin}}$ (kcal/mol/Å) | 1 | | |
| $k_{\text{quad}}$ (kcal/mol/$Å^2$) | 0 | | |
| $k_{\text{repul}}$ (kcal/mol/Å) | 5 | | |
| $\Delta r_c$ (Å) | 10 | | |
| $w_p$ | 0.5 | | |
| Number of NOE re-evaluations | 64 | | |
| Number of MC steps | 25 | | |
| $k_{\text{nb}}$ (kcal/mol/$Å^4$) | 0 | | |
| $s_{\text{nb}}$ | | | |
| Nonbonded interactions | None | | |
| $k_{R\text{gyr}}$ (kcal/mol/$Å^3$) | 0.001 | | |
| $k_{\text{dihed}}$ (kcal/mol/$\text{radians}^2$) | 200 | | |
| $k_{\text{tDB}}$ (kcal/mol) | 0.002 | | |
| *Cooling phase* | | | |
| Duration (ps) | 250 | 250 | 250 |

| | | | |
|---|---|---|---|
| $k_{\text{lin}}$ (kcal/mol/Å) | 1 → 30 | 0 | 0 |
| $k_{\text{quad}}$ (kcal/mol/Å$^2$) | 0 | 3 → 30 | 3 → 30 |
| $k_{\text{repul}}$ (kcal/mol/Å) | 5 | 5 | 5 |
| $\Delta r_c$ (Å) | 10 → 2 | 2 → 0.7 | 2 → 0.7 |
| $w_p$ | 0.5 → 0 | 0.5 → 0 | 0.5 → 0 |
| Number of NOE re-evaluations | 128 | 128 | 128 |
| Number of MC steps | 100 | 100 | 100 |
| $k_{\text{nb}}$ (kcal/mol/Å$^4$) | 0.004 → 1 | 0.004 → 1 | 0.004 → 1 |
| $s_{\text{nb}}$ | 2.0 | 2.0 | 2.0 |
| Nonbonded interactions | All atoms | All atoms | All atoms |
| $k_{R\text{gyr}}$ (kcal/mol/Å$^3$) | 0.001 → 1.25 | 0.001 → 1.25 | 0.001 → 1.25 |
| $k_{\text{dihed}}$ (kcal/mol/radians$^2$) | 200 | 10 → 300 | 10 → 300 |
| $k_{\text{tDB}}$ (kcal/mol) | 0.002 → 2 | 0.002 → 2 | 0.002 → 2 |
